# Toxicity of microspherical and environmentally realistic microplastics in human iPSC-derived cardiomyocytes and cardiac organoids: A comparative study

**DOI:** 10.64898/2026.12.07.771860

**Authors:** Jianyong Ma, Necati Kaval, Hong-Sheng Wang

## Abstract

Micro- and nanoplastics (MNPs) are ubiquitous and persistent environmental contaminants that have been linked to a range of adverse health outcomes, including cardiovascular toxicity. Both microspherical plastic beads and environmentally realistic particles have been used as exposure materials in experimental MNP studies, creating challenges for cross-study comparisons and toxicity assessment. In the present study, we compared the cardiotoxic effects of commercial polystyrene microspherical beads (PS-beads) and environmentally realistic polystyrene particles (PS-ER) in human induced pluripotent stem cell-derived cardiomyocytes (hiPSC-CMs) and human cardiac organoids. PS-ER particles were generated using a solvent-precipitation method, and the two particle types had similar nominal sizes (peak hydrodynamic diameters of at ∼530 and ∼630 nm) and size distributions. Compared with PS-beads, PS-ER exposure caused greater shortening of action potential duration and a greater increase in mitochondrial superoxide production in hiPSC-CMs, as well as greater cell damage, as measured by lactate dehydrogenase (LDH) release, in cardiac organoids. In contrast, PS-beads caused greater suppression of Ca^2+^ transients in both cardiomyocytes and cardiac organoids. The two particle types induced similar levels of reactive oxygen species (ROS) production in myocytes and similar reductions in contractile function in cardiac organoids. These findings demonstrate that MNPs adversely affect multiple endpoints related to cardiac physiology and function, oxidative stress, and cell damage in human cardiac models, and that spherical and environmentally realistic MNPs exhibit distinct, endpoint-specific toxicity profiles. Our study reinforces the critical need to identify and adopt standardized, environmentally realistic reference materials across the MNP field.

## INTRODUCTION

Environmental microplastics and nanoplastics (MNPs) are plastic particles smaller than 5 mm and 1 µm in size, respectively [1,2]. They are generated through progressive degradation and fragmentation of mismanaged waste plastics, or are intentionally produced as industrial abrasives and additives in consumer cosmetics [3,4]. These non-biodegradable particles have widely contaminated terrestrial, marine, atmospheric compartments, and the human food chain on a global scale [5,6]. Human MNPs exposure is widespread via ingestion, inhalation, and dermal contact, with ingestion of contaminated food and water being the most common exposure route [7,8]. Once inside the human body, MNPs, particularly nanoplastics, can cross biological barriers, enter the systemic circulation, and reach secondary organs including the liver, kidney, brain, and heart [9–11]. Organs and systems that may be adversely affected by MNPs exposure, based on current evidence, include the gastrointestinal tract and liver [12,13], the central nervous system [14], the lungs [15,16], the reproductive and endocrine systems [17], and the cardiovascular system [18].

The most compelling evidence of the cardiovascular toxicity of MNPs is the finding that patients with MNPs in their carotid artery plaques had a 4.5-fold higher risk of cardiovascular events, including heart attack, stroke, and death from any cause [19]. A 2025 study reported that elevated polyvinyl chloride (PVC) MNPs in coronary blood correlated with an increased risk of major adverse cardiac events, including recurrent myocardial infarction, heart failure, reduced cardiac function, and non-accidental death, in patients with myocardial infarction [20]. In addition, a recent study showed that MNPs were detected at higher concentration and greater polymer diversity in the bloodstream of myocardial infarction patients [21]. Rodent whole animal exposure and in vitro cardiac myocyte studies have shown that MNPs can cause cardiac toxicities including cardiac dysfunction and injury, myocardial fibrosis and cardiac remodeling, inflammation, oxidative stress, mitochondrial dysfunction, and electrophysiological abnormalities [22–26]. In a past study, we showed that long-term exposure to low dose MNPs reduced myocyte contractility and Ca^2+^ transient amplitude, exacerbated hypertrophy, and caused mitochondrial dysfunction in human iPSC-derived cardiomyocytes (hiPSC-CMs) [27].

The MNPs field is rapidly evolving. Most early MNPs experimental exposure studies as well as many recent studies used commercial spherical particles, mostly of the polystyrene (PS) polymer type, as exposure materials. These PS microsphere MNPs are readily available, uniform in morphology and size distributions, and offer excellent experimental reproducibility and cross-study comparability [28,29]. Studies using microsphere particles provide crucial information on the toxicity of MNPs. However, there are considerable distinctions between PS microsphere MNPs and natural environmental MNPs. Unlike commercial PS MNPs, real-life environmental MNPs are generated through degradation and fragmentation of plastics in the environment and have heterogeneous and irregular shapes, broad size distributions, and variable polymer compositions [30,31]. Concerns have been raised regarding the environmental relevance of toxicity data generated using spherical PS particles, and the generation and use of MNPs that mimic real-life environmental MNPs have been identified as an urgent need in MNPs research [32–34].

More recent studies have increasingly adopted environmentally realistic (or “true-to-life”) MNPs generated using cryomilling or solvent-assisted fragmentation [35–38]. Compared with PS microspheres, these MNPs more closely resemble environmental particles in terms of shape randomness and irregularity, surface roughness, broad size range, and polymer diversity [33,39]. These differences in physicochemical characteristics can influence particle aggregation, cellular uptake, biodistribution, and biological responses, potentially resulting in toxicological outcomes that differ between environmentally realistic versus PS microsphere MNPs [40–42].

The evolving exposure materials create a challenge for interpreting the large body of existing studies using spherical PS-beads and for reconciling them with current and future studies utilizing environmentally realistic MNPs. As such, understanding the toxicities produced by microspherical versus environmentally realistic MNPs is crucial for accurate human and ecological risk assessments. Despite this need, few direct comparative studies currently exist. This gap is particularly pronounced in the cardiovascular system, where the vast majority of existing experimental studies, our own past study included, used PS microsphere MNPs. In the present study, we compared the toxicological effects of concentration- and size-matched PS microspheres versus environmentally realistic PS MNPs, generated using a solvent method, in hiPSC-CMs and human cardiac organoids to determine the influence of particle morphology realism on cardiac toxicity outcomes in human-relevant cardiac models.

## METHODS

### Materials and chemicals

Bulk polystyrene (PS) pellets (average *M_w_* 45,000, diameter ∼5 mm) were purchased from Scientific Polymer Products Inc. (Ontario, NY, USA) and used as feedstock for generating environmentally realistic particles. Commercial spherical polystyrene microparticles (PS-beads; product no. 59769) were purchased from MilliporeSigma (Burlington, MA, USA) as a 10% w/w aqueous suspension (in deionized water without surfactants added) and stored at 2–8 °C. According to the manufacturer’s certificate of analysis, these particles had a nominal diameter of 0.500 µm and a calibrated diameter of 0.495 µm (SD 0.011 µm; CV 2.3%), with a particle density of 1.05 g/cm³. Analytical-grade toluene, acetone, and isopropanol were from Fisher Scientific (Pittsburgh, PA, USA); other reagents were from Sigma-Aldrich (St. Louis, MO, USA) unless otherwise stated. Particle preparation used an ONiLAB ONI12-S magnetic stirrer/hot plate (ONiLAB, Walnut, CA, USA), a DK Sonic ultrasonic bath (DK SONIC, Shenzhen, China), an Eberbach horizontal shaker (Eberbach Corporation, MI, USA), and a Sorvall Legend XTR centrifuge (Thermo Scientific, MA, USA), with deionized water from a Millipore Milli-Q Plus system (0.22 µm final filter; MilliporeSigma, Burlington, MA, USA). Solutions for cell culture and exposure were prepared with ultrapure water (18 MΩ; <6 ppb total oxidizable organics) from a Milli-Q IQ7000 system (MilliporeSigma, Burlington, MA, USA).

### Preparation of environmentally realistic PS MNPs

Environmentally realistic PS MNPs (PS-ER) were generated using a solvent-precipitation method, by dissolving PS pellets in a 40/60 ratio toluene/acetone mixture then precipitating the dissolved polystyrene in isopropyl alcohol (IPA). In a typical preparation, 1 g of PS pellets and 40 mL toluene were added to a 250 mL round-bottom glass flask, and the mixture was stirred on a magnetic stirrer at room temperature. The pellets dissolved after adding 60 mL of acetone, forming a 1% w/v clear solution. Next, 500 mL of IPA was added to a 1 L glass flask, and the solvent was stirred vigorously at 400 rpm. While the IPA was constantly stirred, the polystyrene solution was added dropwise in about 1 mL aliquots. To remove organic solvents, the suspension was divided into several 50 mL polypropylene tubes and centrifuged at 10,000 rpm for 3 min. After removal of the solvent mixture supernatant, PS particles were collected, resuspended in IPA, and centrifuged as described above. This process was repeated until no toluene was detected by FTIR. Resulting PS particles were then washed multiple times with DI water until no IPA was detected by FTIR. After the final wash, PS MNPs were suspended in DI water with 0.25% Tween 80 as a dispersant and stored in glass vials. The PS mass content of the final suspension was determined gravimetrically: 1 g of suspension was dried overnight in an aluminum foil cup on a hot plate at 90 °C and the dry residue was weighed to calculate the weight percentage (% w/w), which was used to prepare all exposure concentrations. This procedure recovers approximately 70–80% of the starting polystyrene, with the remainder lost during washing and centrifugation.

### Characterization of PS particles

Both particle types (PS-beads and PS-ER) were characterized in parallel using identical methods and instrument settings so that the two preparations could be compared directly. Polymer identity and bulk chemical purity of both preparations were confirmed by FTIR, which also verified the absence of residual solvent and other contaminants.

Morphology was imaged by scanning electron microscopy (SEM; Apreo C, Thermo Scientific, MA, USA). A drop of particle suspension was applied to a pre-cleaned silicon chip, air dried, and sputter-coated with 10 nm gold (Denton Desk II, Denton Vacuum, LLC, NJ, USA);both particle types were processed identically and imaged at the same magnification. Silicon chips from the cell exposure studies were gold-coated in the same way before imaging. Hydrodynamic size distribution and zeta potential were measured with a Zetatrac analyzer (Microtrac Inc., PA, USA) at room temperature. The analyzer sample well was washed with IPA followed by deionized water before each use. For measurement, both PS-beads and PS-ER were diluted in deionized water to a final concentration of 100 mg/L. Samples (∼2 mL) were sonicated in an ultrasonic bath for 5 min immediately before measurement to ensure uniform dispersion.

Whereas FTIR characterizes the bulk preparation, Raman microscopy was used to identify particles at single-particle resolution in situ within the cell culture matrix. Raman spectra were acquired on a Renishaw inVia spectrometer (Renishaw plc, Wotton-under-Edge, UK) coupled to a Leica DM2500 M microscope (Leica Microsystems, Wetzlar, Germany) with a 633 nm HeNe laser, from samples prepared on silicon chips. Spectra were collected from bulk reference polystyrene and from individual PS-beads and PS-ER particles within the hiPSC-CM culture matrix following exposure. Spectra were recorded over 1100–3200 cm⁻¹, above the range in which the silicon substrate contributes peaks, using a 100× objective (NA 0.85) at 10 s exposure and 10 accumulations. Signals from individual submicron particles within the cell culture matrix were weak relative to bulk polystyrene; spectra were therefore averaged and smoothed to improve the signal-to-noise ratio.

### Culture of hiPSC-CMs

Commercially sourced hiPSC-CMs (iCell cardiomyocytes, donor 01434, catalog R1059; >98% cardiomyocyte purity per manufacturer’s certificate of analysis) were supplied by FUJIFILM Cellular Dynamics, Inc. (FCDI; Madison, WI, USA). Handling followed the protocol established in our earlier work with this cell system [27,43,44]. Following thaw, cells were seeded at 5 × 10 viable cells per well into ibidi 18-well µ-Slides (cat. no. 81816, ibidi USA, Inc., Fitchburg, WI, USA) pre-coated with 0.1% gelatin (STEMCELL Technologies, Vancouver, BC, Canada), using iCell Cardiomyocytes Plating Medium, and maintained at 37 °C under 5% CO_2_. One day after seeding, plating medium was exchanged for iCell Cardiomyocytes Maintenance Medium, which was thereafter renewed on alternate days. By day 4 post-seeding, the cells formed a spontaneously and synchronously beating monolayer, defining the start of exposure; assays were performed on culture days 5 through 12.

### Fabrication of human cardiac organoids

Human cardiac organoids were fabricated as described previously [43,44]. Cryopreserved human primary cardiac fibroblasts (cat. no. C-12375; PromoCell, Heidelberg, Germany) and iCell Endothelial Cells (cat. no. C1114; FCDI) were combined with hiPSC-CMs at a 5:4:1 ratio (hiPSC-CMs:cardiac fibroblasts:endothelial cells) in co-culture medium at a total concentration of ∼2.0 × 10 cells/mL. Co-culture medium was prepared by mixing Endothelial Cell Growth Medium (cat. no. C-22110; PromoCell) with iCell Cardiomyocytes Maintenance Medium at a 1:4 (v/v) ratio. Non-adhesive agarose hydrogel molds containing 35 microwells were prepared from commercial master micro-molds (MicroTissues Inc., Providence, RI, USA) and equilibrated in co-culture medium. The cell suspension (75 µL, ∼150,000 cells) was added to each mold; after cells settled (10 min), additional co-culture medium (2.5 mL/well) was added. Molds were maintained undisturbed at 37 °C, 5% CO_2_. After 2 days of self-assembly, spheroid-like organoids of 200–300 µm diameter formed and contracted spontaneously. Organoids were dislodged from the molds, harvested into glass bottom ibidi 18-well µ-Slides (cat. no. 81817; ibidi USA, Inc., Fitchburg, WI, USA), and maintained in culture prior to exposure.

### Exposure design

A graded series of PS-beads and PS-ER stock suspensions (2, 10, and 100 g/L in deionized water containing 0.25% (w/v) Tween 80) was prepared so that every exposure concentration could be reached by an identical dilution into culture medium. Stocks were sonicated for 10 min in an ultrasonic bath immediately before use, and fresh stock and exposure medium were prepared at each medium change. Each exposure concentration was obtained by a 1:1000 dilution of the corresponding stock, giving a constant vehicle load of 0.1% (v/v) and a final Tween 80 concentration of 2.5 mg/L (0.00025% w/v) at every particle concentration tested. This is below the critical micelle concentration of polysorbate 80 (∼15 mg/L), and control cultures received particle-free vehicle at the same final concentration. Exposure of hiPSC-CMs began on day 4 of culture, when spontaneous rhythmic contraction was established, and continued for 2 days at 2 mg/L. Organoids were transferred to ibidi 18-well µ-Slides and cultured for 24 h before exposure, then exposed for 2 days at 2 mg/L for intracellular Ca²⁺ and contractility measurements, and for 2 days at 100 mg/L (PS-beads) or 2, 10, and 100 mg/L (PS-ER) for lactate dehydrogenase (LDH) cytotoxicity measurements. The primary exposure concentration (2 mg/L) was selected to reflect reported MNP levels in human blood (typically in the sub- to low-mg/L range, ∼0.2–4.7 mg/L) [10,45,46], whereas higher concentrations (10 and 100 mg/L) were included to evaluate acute dose-dependent cytotoxicity.

### Confocal imaging of action potential in hiPSC-CMs

Action potentials were measured using the FluoVolt^TM^ membrane potential kit (cat. no. F10488; Thermo Fisher Scientific, MA, USA) as described previously [44]. Briefly, hiPSC-CMs were stained with FluoVolt working solution (1:100 component B and 1:1000 component A in culture medium) for 45 min at 37 °C under 5% CO_2_. Following two washes with fresh medium and a further 30 min de-esterification period, monolayers were imaged using a Leica Stellaris 8 confocal microscope (Leica Microsystems, Wetzlar, Germany) fitted with a high-speed resonant scanner at 37 °C and 5% CO_2_ with excitation at 522 nm; emission >535 nm was recorded continuously for 5 min, after signals had stabilized under control conditions. Image processing and data analysis were performed using Leica LAS X (Leica Microsystems) and Clampfit 10.3 (Molecular Devices, CA, USA). For each recording, a normalized AP trace profile was generated, and the action potential duration at 50% and 90% repolarization (APD_50_ and APD) were calculated as the mean values from at least three consecutive action potential cycles.

### Confocal imaging of Ca^2+^ transients in hiPSC-CMs and cardiac organoids

Intracellular Ca²&#x25A1; handling was assessed in spontaneously beating hiPSC-CM monolayers and in cardiac organoids using the fluorescent indicator Fluo-4 AM, following the approach taken in our previous studies [27,43]. Samples were incubated with 3 µM Fluo-4 AM (cat. no. F14201, Thermo Fisher Scientific, MA, USA) together with 0.1% (v/v) Pluronic F-127 (cat. no. P3000MP, Thermo Fisher Scientific) in culture medium for 30 min at 37 °C and 5% CO_2_. The loading solution was then replaced with fresh medium, and the dye was allowed to de-esterify for a further 20 min. Recordings were made on the Leica Stellaris 8 confocal microscope fitted with a high-speed resonant scanner, with samples held throughout at 37 °C, 5% CO_2_, and high humidity. Excitation was at 488 nm, and emission was collected above 500 nm. Each field was recorded continuously for at least 20 s; monolayers were acquired at 512 × 16 pixels and 125 frames/s, and organoids at 512 × 64 pixels and 85 frames/s. Traces were extracted and analyzed in Leica LAS X and Clampfit 10.3. Fluorescence was expressed relative to resting baseline (F/F_0_); transient amplitude was taken as peak fluorescence divided by baseline fluorescence, and time to 50% Ca²&#x25A1; decay was measured from the onset of the transient to the point of half decay.

### Contraction analysis in cardiac organoids

Contractile function of cardiac organoids was assessed as described previously [43]. Briefly, bright-field movies of spontaneously contracting organoids were recorded in culture medium at 37 °C under 5% CO&#x25A1; for at least 20 s, comprising at least 10 contraction episodes, using the Leica Stellaris 8 confocal microscope with a 20× objective at 100 frames/s. Contraction was quantified from the movies using the automated open-source MUSCLEMOTION macro in ImageJ (National Institutes of Health, Bethesda, MD, USA) [47], which measures frame-to-frame changes in pixel intensity corresponding to movement during contraction and relaxation. Motion traces were generated and used to quantify contraction amplitude (a.u.), contraction duration (ms). For each organoid, two imaging fields were recorded, each encompassing half of the organoid circumference; values from both fields were averaged to yield a single value per organoid.

### ROS and mitochondrial superoxide measurements

Intracellular reactive oxygen species (ROS) and mitochondrial superoxide were measured as described previously [27]. Briefly, hiPSC-CMs were washed with pre-warmed PBS and incubated with 1 µM CellROX Green (cat. no. C10444; Thermo Fisher Scientific) for 30 min at 37 °C, protected from light, with Hoechst 33342 (1 µg/mL; cat. no. 62249, Thermo Fisher Scientific) added for the final 10 min for nuclear counterstaining. For mitochondrial superoxide, cells were incubated with 5 µM MitoSOX Red (cat. no. M36008; Thermo Fisher Scientific) for 15 min at 37 °C, protected from light, with Hoechst 33342 (1 µg/mL) added for nuclear staining. Cells were washed with pre-warmed PBS and imaged on the Leica Stellaris 8 confocal microscope with excitation/emission wavelengths at 488/520 nm (CellROX Green), 510/580 nm (MitoSOX Red), and 405/461 nm (Hoechst 33342). Consistent acquisition settings were maintained across all samples. Images were analyzed with Leica LAS X and ImageJ: background-subtracted mean fluorescence intensity was quantified across multiple randomly selected fields per well and expressed relative to the control.

### Measurement of cardiac organoids LDH release

Cytotoxicity in human cardiac organoids was evaluated by measuring LDH release into the culture medium using the In Vitro Toxicology Assay Kit (cat. no. TOX7; Sigma-Aldrich, St. Louis, MO, USA) according to the manufacturer’s instructions. An equal number of organoids (5 organoids/well) was distributed into each well. Following 2 days of exposure to vehicle control, PS-beads (100 mg/L), or PS-ER (2, 10, and 100 mg/L), culture supernatants (∼100 µL/well) were collected from each well and centrifuged at 250 × *g* for 4 min to pellet cellular debris and suspended particles. Aliquots of clarified supernatant (50 µL) were transferred to a 96-well flat-bottom microplate and mixed with twice the sample volume (100 µL) of freshly prepared LDH assay mixture containing equal volumes of LDH Assay Substrate Solution, 1× LDH Assay Cofactor Preparation, and LDH Assay Dye Solution. Plates were protected from light and incubated for 20–30 min at room temperature, and the enzymatic reaction was terminated by adding 1/10 volume (20 µL) of 1 N HCl to each well. Absorbance was measured spectrophotometrically at 490 nm with background correction at 690 nm using a BioTek Synergy H1 microplate reader (Agilent Technologies, CA, USA). Cell-free culture medium containing the corresponding particle concentrations served as background/interference controls, and LDH release was expressed relative to the vehicle control group.

### Immunofluorescent staining of cardiac organoids

Whole-mount immunofluorescent staining of human cardiac organoids was performed as described previously [43,44]. Briefly, organoids were washed three times with 1× PBS (diluted from 10× PBS; cat. no. 70011044, Thermo Fisher Scientific) and fixed in 4% paraformaldehyde (cat. no. J19943.K2, Thermo Fisher Scientific) for 30 min at room temperature. After three washes with PBS, fixed organoids were permeabilized overnight at 4 °C in PBS containing 0.3% Triton X-100 (cat. no. A16046-AE, Thermo Fisher Scientific) and 1% bovine serum albumin (BSA; cat. no. A7906, Sigma-Aldrich, St. Louis, MO, USA), followed by blocking in PBS containing 3% BSA for 2 h at room temperature. Organoids were then incubated for 72 h at 4 °C with primary antibodies diluted in PBS containing 1% BSA: mouse anti-cardiac troponin T (1:200; cat. no. MA5-12960, Thermo Fisher Scientific) and mouse anti-sarcomeric α-actinin (1:200; cat. no. MA1-22863, Thermo Fisher Scientific). After washing with PBS, samples were incubated with Alexa Fluor Plus 488-conjugated goat anti-mouse IgG (H+L) secondary antibody (1:500; cat. no. A32723, Thermo Fisher Scientific) for 24 h at 4 °C. Finally, organoids were washed three times with PBS and counterstained with Hoechst 33342 (1 µg/mL) for 2 h at room temperature. Three-dimensional z-stack images were acquired on the Leica Stellaris 8 confocal microscope and reconstructed using Leica LAS X software.

### Statistical analysis

Data are presented as mean ± standard deviation (SD). Experiments were performed in at least 3 independent replicates unless otherwise indicated; because hiPSC-CMs and other non-cardiac cells were obtained commercially as pre-differentiated cells, independent replicates refer to separate platings from the same lot rather than independent differentiations. The experimental unit differed by assay. For hiPSC-CM action potential and Ca²⁺transient imaging, *n* refers to the number of wells, with each well contributing a single averaged value to its group. For hiPSC-CM ROS and mitochondrial superoxide measurements, fluorescence intensity was averaged across all fields imaged within a well and n refers to the number of wells. For organoid LDH measurements, *n* refers to the number of wells, each containing 5 organoids whose culture medium was assayed. For organoid Ca²⁺transient and contractility measurements, organoids were maintained at 2–3 per well, and *n* refers to the number of individual organoids measured.

Data sets were checked for normal distribution using the Shapiro–Wilk test before analysis. Statistical significance was assessed using one-way ANOVA with Tukey’s multiple comparison test for comparisons among control, PS-beads, and PS-ER groups, as well as for the LDH concentration-response experiment. Data were analyzed with Clampfit 10.3 and Leica LAS X imaging software and graphed with GraphPad Prism 11 (GraphPad Software, CA, USA). P < 0.05 was considered statistically significant.

## RESULTS

### Characterization of PS MNPs

The morphology of PS MNPs was characterized using SEM. Commercial PS beads (PS-beads) were uniform and spherical (Fig 1A, left). By contrast, PS particles produced using the solvent-precipitation method had irregular and random shapes with jagged edges (Fig 1A, right), resembling MNPs found in the natural environment [2,3,39,48]. These particles are referred to hereafter as environmentally realistic PS MNPs (PS-ER). DLS analysis showed that the peak hydrodynamic diameter of PS-beads was 530 nm (Fig 1B, left). For PS-ER, production conditions were selected such that both the peak diameter (629 nm) and the size distribution were similar to those of PS-beads (Fig 1B, right). In this way, the two MNPs were of comparable particle numbers at the same weight concentration, thereby reducing the number of major variables to one (particle morphology) and making the subsequent comparative analyses easier to interpret. Zeta potential was +39.1 mV for PS-beads and +19.7 mV for PS-ER.

**Figure 1.**
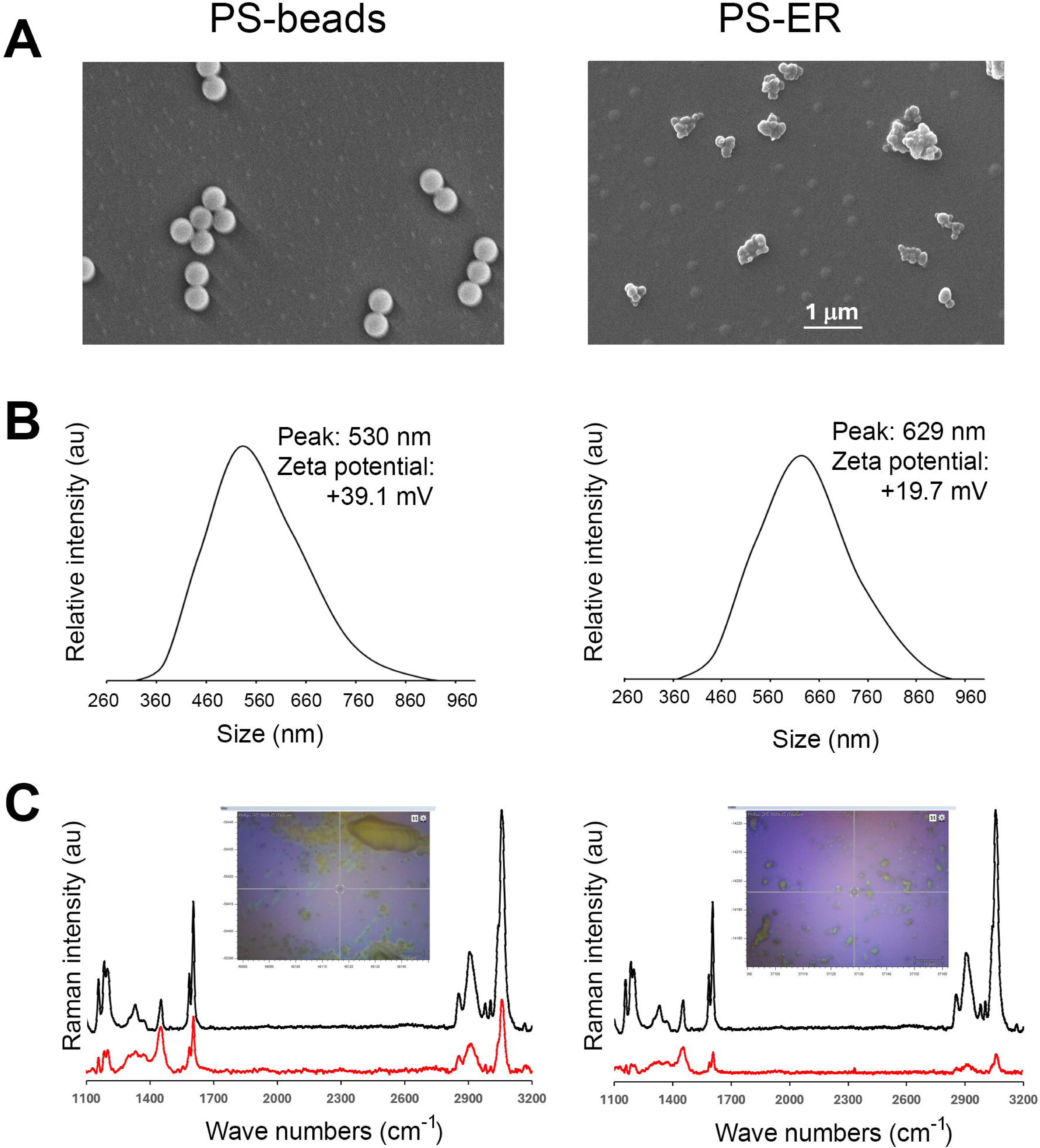
Characterization of microspherical and environmentally realistic polystyrene MNPs. (**A**) Representative SEM images of commercial polystyrene microspherical beads (PS-beads, left) and environmentally realistic polystyrene particles (PS-ER, right). Scale bar, 1 µm. (**B**) Hydrodynamic size distributions measured by DLS, with peak diameter and zeta potential indicated, for PS-beads (left) and PS-ER (right). (**C**) Raman spectra of PS-beads (left) and PS-ER (right) detected in situ within the hiPSC-CM culture matrix following exposure. Insets show the microscope field, with the interrogated particle marked by the crosshair; black traces, bulk reference polystyrene; red traces, the individual particle shown in the inset.

Raman spectroscopy was used to detect and analyze both PS particles (Fig 1C). Raman spectra were collected from reference standard PS (black lines) and from individual particles of PS-beads (left) and PS-ER (right) in the hiPSC-CMs culture matrix following exposure. Both particle spectra reproduced essentially all of the prominent peaks associated with polystyrene. Specifically, the peak at 3000 cm^-1^ corresponded to aromatic C-H stretching while the lower peak at around 2800 cm^-1^ represented stretching vibrations of the C-H bonds in the polymer backbone (aliphatic C-H). The double peaks at 1580 and 1600 cm^−1^ corresponded to aromatic C=C stretching and ring-skeletal stretching, respectively. It is important to note that the broader and unusually intense aliphatic C-H band at 2800 cm^-1^ is ascribed to overlapping C-H signal from the cell culture matrix in which the PS particles were embedded.

### Effect of MNPs on electrical and Ca^2+^ handling properties of hiPSC-CMs

hiPSC-CMs were exposed to either PS-beads or PS-ER MNPs at 2 mg/L for two days and the impact of the two types of MNPs on action potential properties was examined (Fig 2). Myocytes exhibited broad action potential waveforms characteristic of the hearts of large animals including humans [49,50] and rhythmic excitations (Fig 2A). Excessive shortening of action potential duration (APD) is proarrhythmic and is the pathological underpinning of arrhythmias such as short QT-syndrome [51,52]. Exposure to both MNPs shortened APD and PS-ER had a larger effect size. PS-ER, but not PS-beads, shortened average APD_50_ from 0.47 to 0.39 s (P < 0.01; Fig 2B). While both PS-beads and PS-ER shortened average APD_90_ (0.61, 0.53, and 0.46 s, for control, PS-beads, and PS-ER, respectively), the effect of PS-ER was larger (P < 0.01 vs PS-beads; Fig 2C). Beating rate was not affected by either MNP type, indicating that the APD changes were not secondary to a shift in cycle length (Fig 2D).

**Figure 2.**
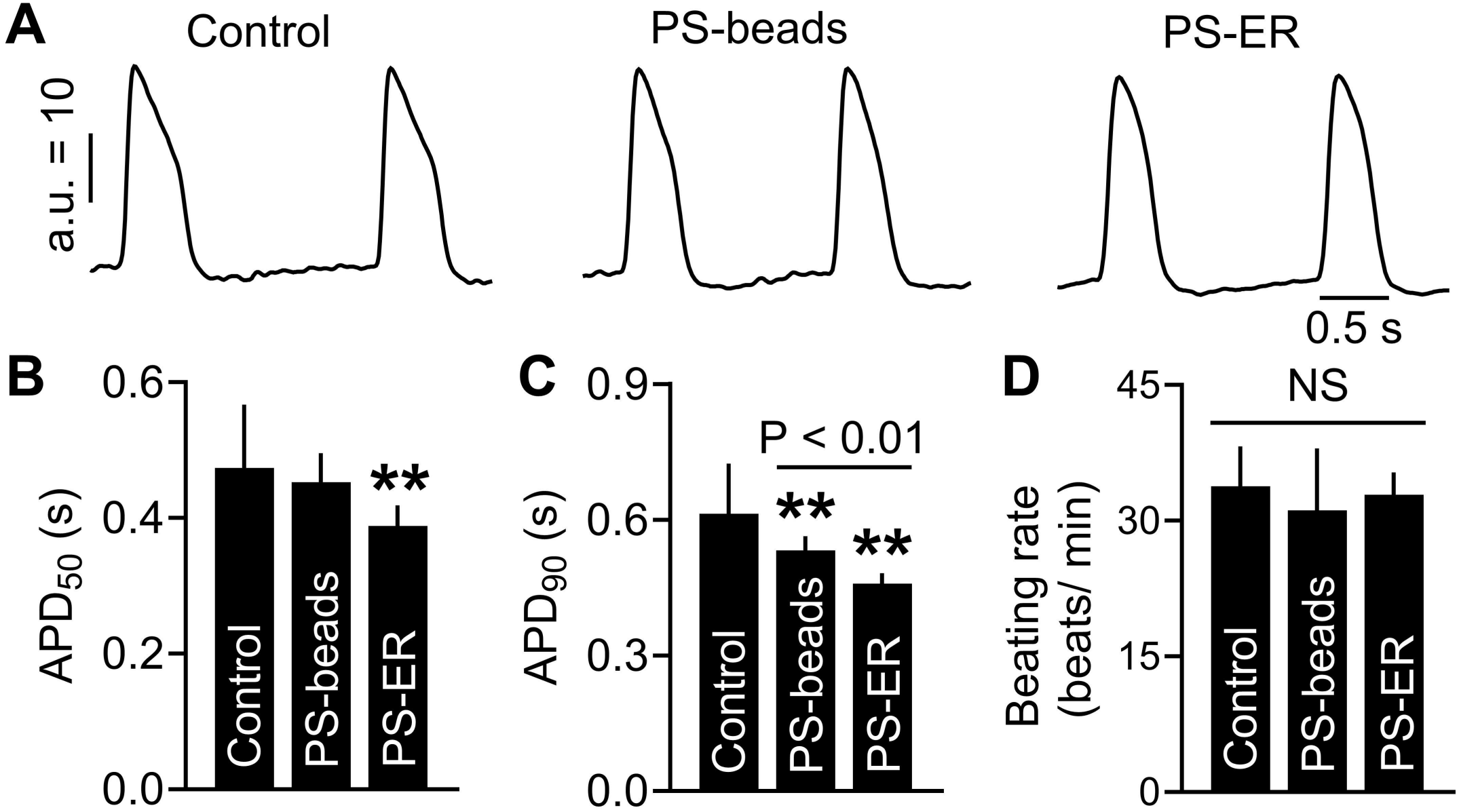
Effects of PS-beads and PS-ER on action potential properties of hiPSC-CMs. hiPSC-CMs were exposed to 2 mg/L PS-beads or PS-ER for 2 days. (**A**) Representative optical action potential traces recorded with FluoVolt in control, PS-beads, and PS-ER groups. (**B**) Action potential duration at 50% repolarization (APD□). (**C**) Action potential duration at 90% repolarization (APD□). (**D**) Spontaneous beating rate. N = 15-20 wells from 4-5 independent platings per group. **P < 0.01 vs. control; NS, not significant.

Consistent with our previous results [27], both PS MNPs significantly decreased the amplitude of Ca^2+^ transients, and the effect size of PS-beads was larger than that of PS-ER (Fig 3). The average Ca^2+^ transient amplitude (F/F_0_) decreased from 0.74 in control to 0.51 and 0.63 in the PS-beads and PS-ER groups, respectively; P < 0.05 for PS-beads vs PS-ER (Fig 3B). PS-beads, but not PS-ER, also slightly slowed the decay of the Ca^2+^ transients (P < 0.05 vs control; Fig 3C), indicating suppressed sarcoplasmic reticulum Ca^2+^ reuptake. The average time to 50% Ca^2+^ decay was 0.445 s in control and 0.478 and 0.457 s in PS-beads and PS-ER, respectively.

**Figure 3.**
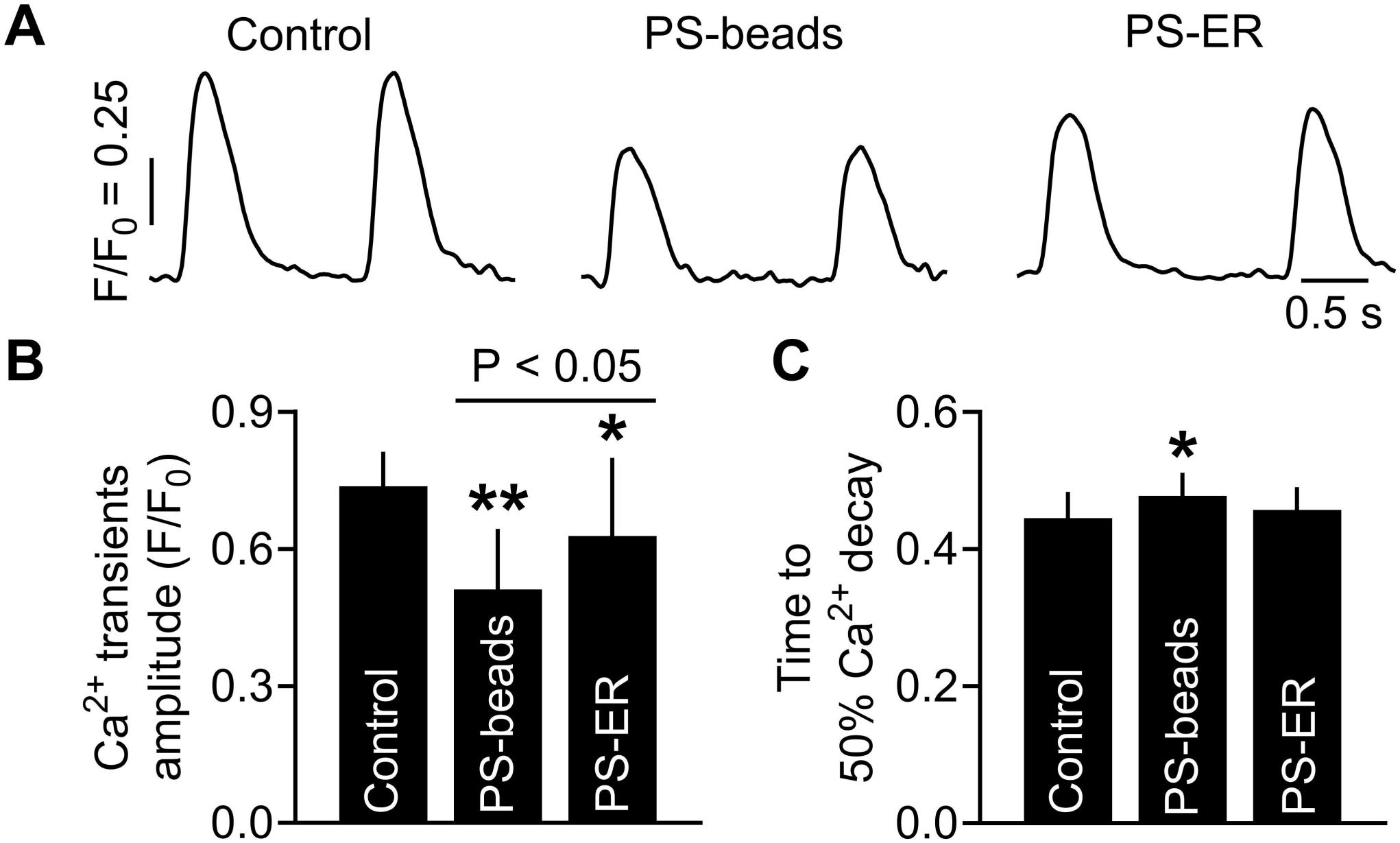
Effects of PS-beads and PS-ER on Ca² transients in hiPSC-CMs. hiPSC-CMs were exposed to 2 mg/L PS-beads or PS-ER for 2 days. (**A**) Representative Fluo-4 Ca²⁺ transient traces in control, PS-beads, and PS-ER groups. (**B**) Ca²⁺transient amplitude (F/F_0_). (**C**) Time to 50% Ca²⁺decay. N = 15-23 wells from 5-6 independent platings per group. *P < 0.05, **P < 0.01 vs. control.

### Effect of MNPs on oxidative stress and mitochondrial superoxide production in hiPSC-CMs

Existing evidence shows that oxidative stress plays a major role in mediating the toxicity of MNP at the cellular level [27,53,54]. We compared the effect of the two PS MNPs on total intracellular ROS in hiPSC-CMs using the ROS-sensitive dye CellROX Green (Fig 4A, top). PS-beads and PS-ER increased ROS levels by 2.85- and 3.45-fold, respectively (P < 0.01 vs control for both), with no significant difference between the two particle types (P > 0.05; Fig 4B).

**Figure 4.**
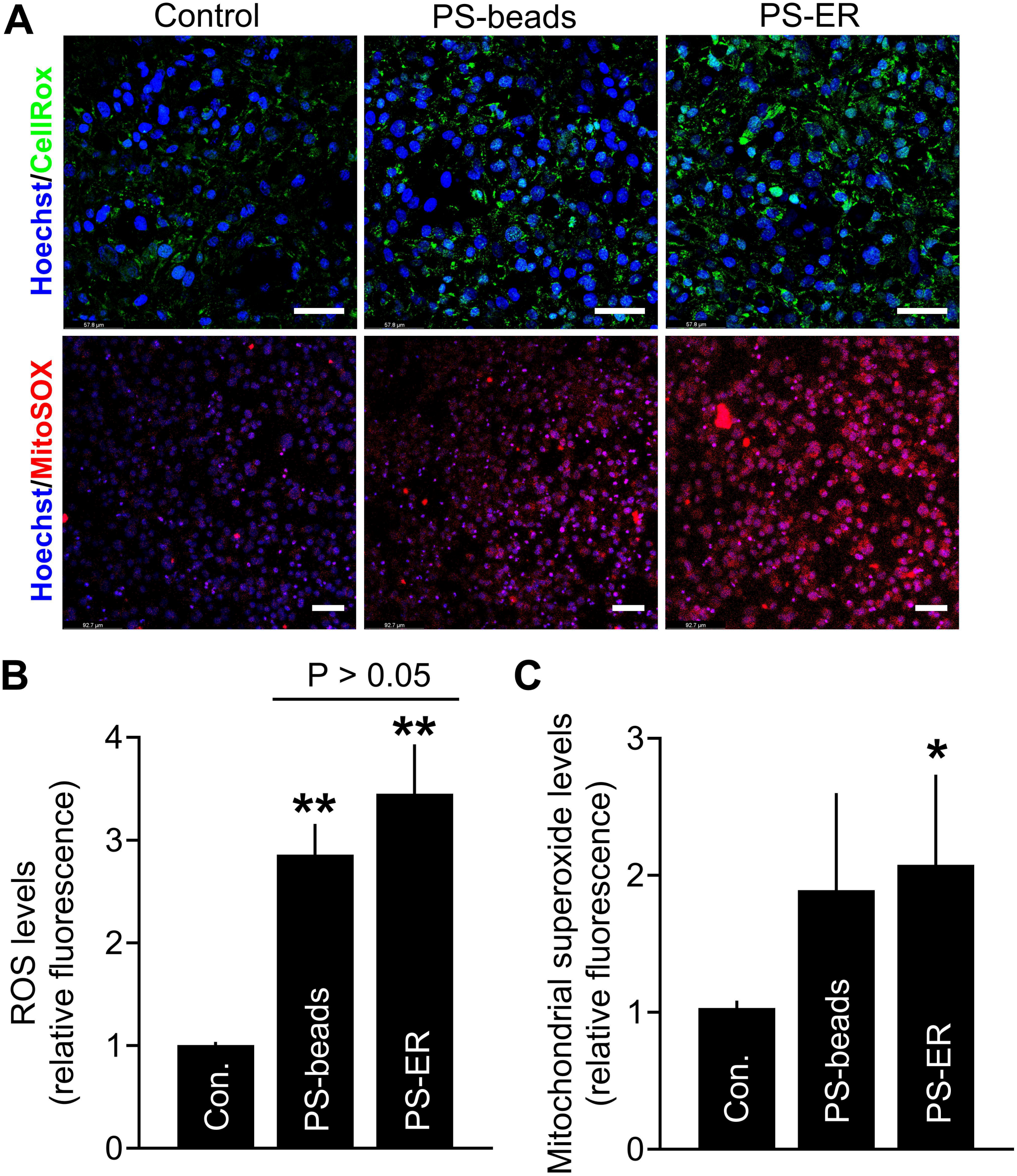
Effects of PS-beads and PS-ER on oxidative stress and mitochondrial superoxide in hiPSC-CMs. hiPSC-CMs were exposed to 2 mg/L PS-beads or PS-ER for 2 days. (**A**) Representative confocal images. Top row, intracellular ROS detected with CellROX Green (green) with Hoechst 33342 nuclear counterstain (blue); scale bar, 50 µm. Bottom row, mitochondrial superoxide detected with MitoSOX Red (red) with Hoechst 33342 (blue); scale bar, 50 µm. (**B**) Quantification of CellROX fluorescence intensity, expressed relative to control. (**C**) Quantification of MitoSOX fluorescence intensity, expressed relative to control. N = 4-5 wells across 3 independent platings per group. *P < 0.05, **P < 0.01 vs. control; Con., control.

Mitochondria are a major source of ROS in cardiomyocytes [55,56], and MNPs have been shown to disrupt mitochondrial function, leading to excessive ROS production [27,57,58]. We therefore examined the impact of the two PS MNPs on mitochondrial ROS levels in hiPSC-CMs using MitoSOX Red, a mitochondria-specific superoxide indicator (Fig 4A, bottom). PS-ER induced a significant increase in mitochondrial superoxide (2.08-fold, P < 0.05 vs control), whereas the increase with PS-beads (1.89-fold) did not reach statistical significance (Fig 4C). Thus, although the two particle types produced comparable increases in total cellular ROS, only PS-ER produced a statistically significant rise in the mitochondrial superoxide pool, suggesting that the subcellular source of oxidative stress may differ between spherical and environmentally realistic particles.

### Effect of MNPs on cell damage in cardiac organoids

MNPs induce cytotoxicity through various mechanisms, including mechanical damage to membranes [40,53,59]. We next examined the effect of the two particle types on cell damage in human cardiac organoids (Fig 5). Organoids were fabricated using hiPSC-CMs, human cardiac fibroblasts and human endothelial cells, and stained positive for cardiac myocyte markers troponin-T and sarcomeric α-actinin (Fig 5A). MNPs-induced cell damage of cardiac organoids was measured using LDH release into the culture medium as a marker. PS-ER exposure caused an increase in culture medium LDH levels in a concentration-dependent manner (Fig 5B). LDH release was unchanged at 2 mg/L, showed a non-significant trend at 10 mg/L, and was significantly elevated at 100 mg/L (2.12-fold increase vs control, P < 0.01). We then compared the two particle types at this concentration (100 mg/L, 2-day exposure; Fig 5C). PS-ER, but not PS-beads, significantly increased LDH release relative to control (1.9-fold, P < 0.05 PS-ER vs control).

**Figure 5.**
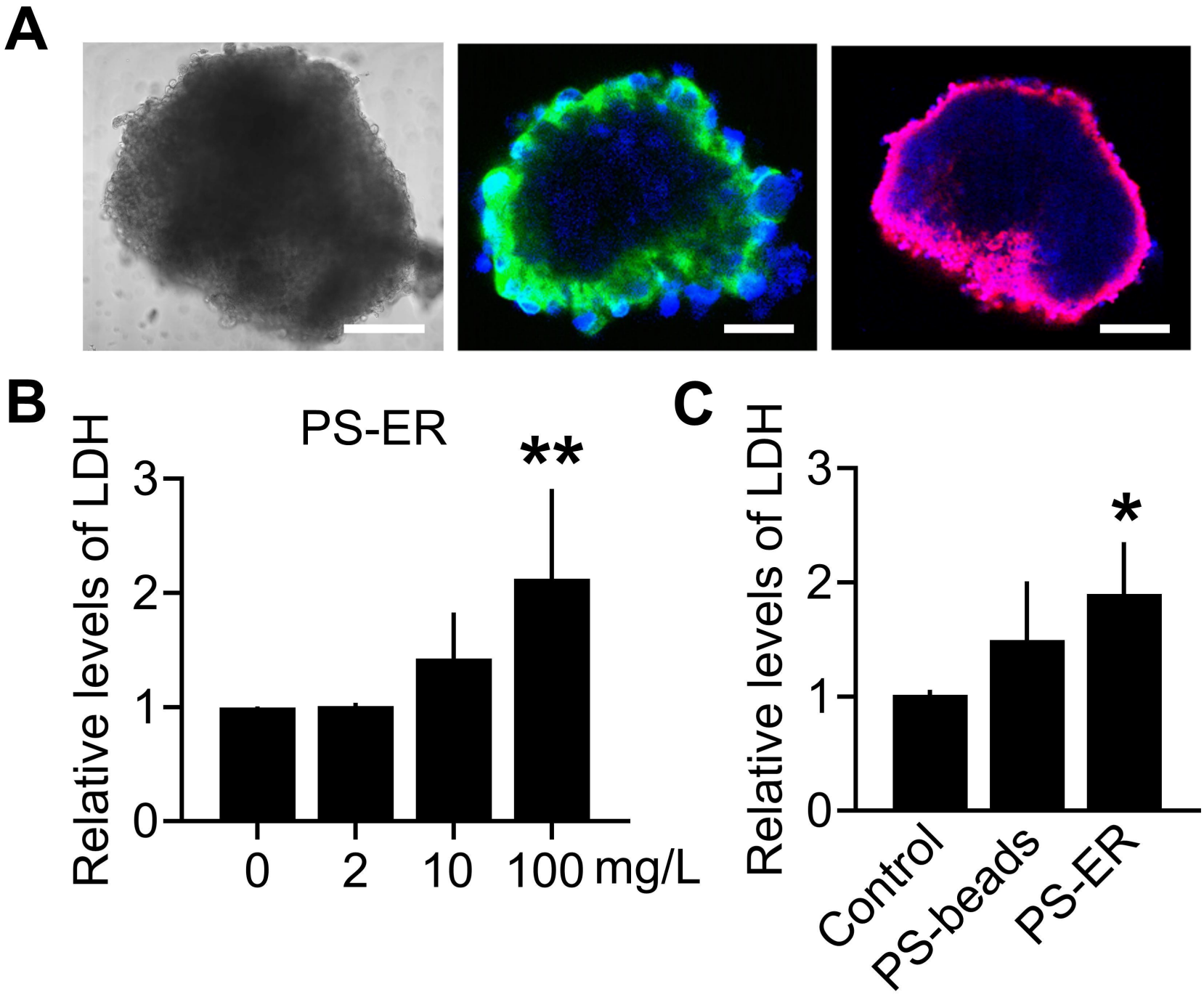
Effect of PS-beads and PS-ER on cell damage in human cardiac organoids. (**A**) Representative images of a human cardiac organoid: brightfield (left), cardiac troponin-T immunofluorescence (green) with Hoechst 33342 (blue) (middle), and sarcomeric α-actinin immunofluorescence (magenta) with Hoechst 33342 (blue) (right). Scale bars, 50 µm. (**B**) Relative LDH release into the culture medium after 2-day exposure to PS-ER at 0, 2, 10, and 100 mg/L. (**C**) Relative LDH release after 2-day exposure to 100 mg/L PS-beads or PS-ER. LDH values are normalized to the control group. N = 3 wells (15 organoids total) per group from 3 independent platings. *P < 0.05, **P < 0.01 vs. control.

### Effect of MNPs on Ca^2+^ dynamics and contractility in cardiac organoids

We next compared the effects of the two particles on cardiac organoid functions. Ca²⁺ transients were recorded from spontaneously contracting organoids (Fig 6A). Mirroring the myocyte level results, PS-beads, but not PS-ER, significantly suppressed Ca^2+^ transient amplitude (F/F_0_= 2.26, 1.48, and 1.74 for control, PS-beads, and PS-ER; P < 0.05 for PS-beads vs control; Fig 6B). PS-beads, but not PS-ER, also prolonged the time to 50% Ca²⁺decay (0.56, 0.82, and 0.69 s for control, PS-beads, and PS-ER; P < 0.05 for PS-beads vs control; Fig 6C). Exposure to MNPs also altered contractile properties of cardiac organoids (Fig 6D). Both PS-beads and PS-ER reduced contraction amplitude (from 84.09 a.u. in control to 59.29 and 56.08 a.u. respectively; P < 0.05 vs control for both; Fig 6E) and prolonged contraction duration (204.2, 251.7, and 253.0 ms for control, PS-beads, and PS-ER; P < 0.05 vs control for both; Fig 6F) with similar effect sizes.

**Figure 6.**
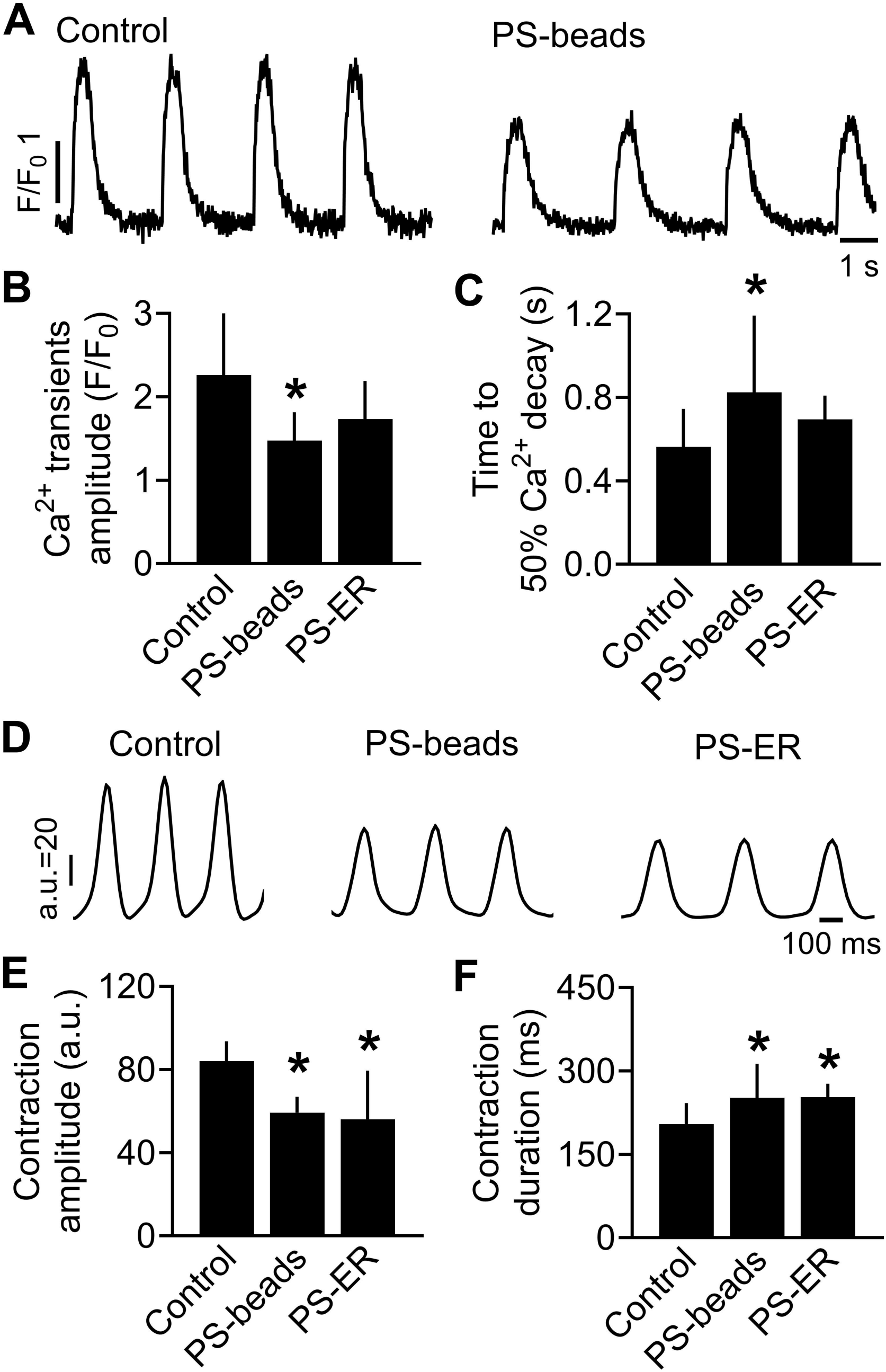
Effects of PS-beads and PS-ER on Ca² dynamics and contractility in human cardiac organoids. Organoids were exposed to **2** mg/L PS-beads or PS-ER for **2** days. (**A**) Representative Fluo-4 Ca²⁺transient traces from control (left) and PS-beads (right) exposed organoids. (**B**) Ca²⁺transient amplitude (F/F_0_). (**C**) Time to 50% Ca²⁺decay. (**D**) Representative organoid contraction traces in control, PS-beads, and PS-ER groups. (**E**) Contraction amplitude. (**F**) Contraction duration. N = 6-13 organoids per group from 3-4 independent platings. *P < 0.05 vs. control.

## DISCUSSION

The distinction between commercial microspherical beads MNPs and environmentally realistic MNPs and their likely difference in biological and toxicological effects are well recognized [28,32,33]. However, direct side-by-side comparisons of the toxicities of these two MNPs are very limited. Here we compared the effects of concentration-, size-, and polymer type-matched microspherical vs environmentally realistic MNPs in hiPSC-derived human cardiomyocytes and cardiac organoids. We showed that the two MNPs had differing effects across a range of cardiac endpoints including myocyte and tissue electrical properties, mechanics and Ca^2+^ dynamics, cell injury, and oxidative stress. Interestingly, while environmentally realistic MNPs had greater effects on action potential duration, cell injury and mitochondrial superoxide production, microspherical MNPs appeared to have greater effect on Ca^2+^ transient. These results demonstrate that microspherical and environmentally realistic MNPs have different and endpoint-specific toxicity profiles in human cardiomyocytes and cardiac organoids in an in vitro exposure setting. These different toxicity profiles can possibly lead to different cardiac pathological outcomes in a real-world long-term exposure setting. Our study reinforces the critical need to identify and adopt standardized, environmentally realistic exposure materials across the MNPs field.

Limited evidence shows that the toxicities of microspherical MNPs differ from those of environmentally realistic MNPs in side-by-side comparisons. For small aquatic organisms, microspherical MNP beads, because of their uniform size and smooth surfaces, are thought to be more readily ingested than irregularly shaped MNPs [60], potentially producing different levels of toxicity. In sheepshead minnow (*Cyprinodon variegatus*), exposure to irregularly shaped MNPs produced greater reduction in swimming behaviors compared with spherical MNPs, and the two MNPs had different effects on ROS-related gene expression changes [61]. In a 42-week low dose exposure study, spherical PS MNPs had larger effects on clearance rate and byssus production in marine mussels than irregularly shaped PVC particles, although the different effect sizes could be attributed to factors other than particle shape, such as polymer type and particle number [62]. In primary human umbilical vein endothelial cells, jagged, irregularly shaped polyethylene terephthalate (PET) and polytetrafluoroethylene (PTFE) MNPs resulted in stronger endothelial stress responses, including vascular inflammation, cholesterol dysregulation, and impaired migration, than spherical PS-beads [63]. Conversely, microspherical PS MNPs produced more severe gut toxicity in zebrafish than environmentally realistic PS MNPs, as measured by structural and histological damage to the intestinal tissue and disruption of gut microbiota [64]. Combined, these studies and our results demonstrate that commercial microspherical MNPs can have distinct toxicological profiles compared with environmentally realistic MNPs, and that microspherical beads have significant limitations when used to assess the toxicity of natural environmental MNPs.

Because the mechanisms underlying MNPs toxicity are very poorly defined at present, we can only speculate on the reason(s) for the different impacts between the two particle types of MNPs in human cardiomyocytes and cardiac organoids. The two MNPs we used were of the same polymer type and concentration and had similar nominal size and size distribution. The differences in their effects were bidirectional and qualitatively distinct, which argues against — though certainly does not exclude — a dose or uptake difference. We consider particle shape a likely contributor to the observed difference in cardiotoxicity profiles. Particle morphology is recognized as one of the primary determinants of MNPs toxicity, significantly influencing how particles interact with, enter, and disrupt cellular architecture [34,65,66]. Jagged and irregularly shaped MNPs are believed to impose greater mechanical stress on cellular membranes, resulting in accelerated membrane disruption, lysosomal instability, and heightened inflammatory responses, and greater cytotoxicity [67]. Irregular or elongated particles may also resist clearance by macrophages and promote persistent inflammation [65]. We showed that at high concentration (100 mg/L), irregularly shaped MNPs, but not spherical particles, caused cell damage in cardiac organoids as indicated by increased LDH release. This is consistent with the notion that jagged-edged particles can induce significant cell death through mechanical membrane damage. Mechanical piercing of membrane can result in lysosomal membrane permeabilization, LDH release, and acute cytotoxicity [68]. Finally, it is worth pointing out that, contrary to the common belief that irregularly shaped MNPs are inherently more toxic than microspherical beads, existing studies and our findings demonstrate a bidirectional trend. These experimental data reveal that environmentally realistic MNPs can exhibit higher or lower toxicity depending on the specific model system and endpoint evaluated.

The vast majority of existing studies on the cardiac toxicities of MNPs used PS spherical beads, and to the best of our knowledge our study is the first to evaluate the cardiac cytotoxicity of environmentally realistic MNPs in human relevant cardiac models. We showed that environmentally realistic MNPs adversely affect a range of endpoints in human cardiac cells and organoids, including suppressed Ca^2+^ dynamics, accelerated action potential repolarization, increased mitochondrial superoxide production and oxidative stress, and increased LDH release. These effects point to cardiac cytotoxicity involving altered physiology and function, stress condition, and cell damage. Such cell-/tissue- level effects may translate to organ- and whole animal-level cardiac toxicity, particularly when combined with additional stressors. It is our general working hypothesis that exposure to environmental contaminants, at typical exposure doses, likely does not result in clinically significant cardiac events in healthy individuals; rather, it is in the predisposed individuals/subpopulations with underlying cardiac pathophysiological conditions that the environmental insult becomes phenotypical [43,44,69–71]. For instance, by suppressing contractility and cardiac function, MNPs exposure may exacerbate diseases such as cardiomyopathy and heart failure, and may worsen the outcome of myocardial infarction (heart attack) where oxidative stress and cell damage play a central role [72,73]. Organ-and whole-animal-level cardiac toxicity of environmentally realistic MNPs remains to be defined.

There are currently two main methods of producing environmentally realistic MNPs, cryomilling and solvent precipitation. The relative strengths and limitations of the two methods are discussed elsewhere [36,37,74] and are beyond the scope of the present study. Here we tested only MNPs produced using the solvent method, and we are examining the cardiotoxicity of cryomilling-generated MNPs in a follow up study. Several further limitations should be noted. Although the two particle types were matched for polymer type, concentration, and nominal size, their zeta potentials differed (+39.1 mV for PS-beads versus +19.7 mV for PS-ER). This is consistent with previous findings that unweathered, lab-generated MNPs derived from bulk polymer exhibit a lower zeta potential magnitude than commercial beads [75,76]. Surface charge influences particle aggregation and cell-particle interaction [77], and may also contribute to the observed differences in toxicities between the two particle types. The cell damage (LDH release) findings in cardiac organoids were observed at 100 mg/L, a concentration above current estimates of human tissue burden [10,19,78], and should be interpreted as a high-dose hazard characterization rather than a prediction of effects at environmental exposure levels. Finally, we recognize that the environmentally realistic MNPs we used here differ from true natural environmental MNPs. Real-world environmental MNPs vary in an array of physicochemical properties including morphology, size, polymer type and mixture composition, weathering state, biocorona, and co-contaminants [79–81]. We focused on MNPs morphology in the present comparative study in order to make the results interpretable. Those other factors are of critical importance to the biological impact and toxicity of MNPs and will be addressed in our future studies.

## CONCLUSION

In a direct side-by-side comparison of PS particles, we found that commercial microspherical beads and environmentally realistic MNPs both produced cardiotoxicity in human iPSC-derived cardiomyocytes and cardiac organoids, but that their toxicity profiles were distinct and endpoint-specific. Critically, the differences were bidirectional; environmentally realistic particles had the greater effect on action potential duration, ROS production, and cell damage, whereas microspherical beads had the greater effect on Ca²⁺handling. Neither particle type was uniformly more toxic than the other. Toxicity data generated with commercial microspheres therefore cannot be assumed to predict the effects of environmentally realistic MNPs, in either direction, and the large existing body of microsphere-based cardiac toxicity literature should be interpreted with that limitation in mind. These findings underscore the urgent need to identify, characterize, and adopt standardized, environmentally realistic reference materials across the MNP field.

## Acknowledgements

This work was supported by the National Institute of Environmental Health Sciences (NIEHS, United States) grant ES037647.

